# (Cornelian) Cherry on Top: A Reference Plastome and Plastid Marker Characterization in *Cornus mas*

**DOI:** 10.64898/2026.12.15.774202

**Authors:** Robert K. Pawlak, Darrell D. Hensley, Ilker Buyuk, Ryan D. Kuster, Margaret E. Staton, Marcin Nowicki

## Abstract

*Cornus mas* L., the type species of *Cornus*, is cultivated for its edible fruits and ornamental value, but its plastid genomic resources remain limited. We assembled and annotated the plastome of *C. mas* ‘Golden Glory’ and evaluated candidate plastid microsatellite-containing amplicons (cpSSRs) in a nursery-derived collection comprising 35 samples representing seven recorded cultivar labels. The plastome was 158,281 bp long encoding 113 unique genes (79 protein-coding, 30 tRNA, and four rRNA), with 37.65% GC content and a quadripartite structure comprising large and small single-copy regions separated by two inverted repeats. Six primer pairs were designed targeting five repeat tracts and yielded amplicons suitable for sequence analysis. The targeted repeat motifs were invariant among the sequences evaluated. Length differences were detected elsewhere in the amplicons: a 26-bp duplication in cpSSR1, and a 4-bp difference in an A-rich tract in cpSSR3. These observations illustrate the value of sequence confirmation for distinguishing variation in targeted SSR motifs from variation elsewhere in the amplified regions. Both the nuclear and plastid trees recovered *C. mas* and *C. officinalis* as sister taxa, with 100% support in each analysis (support values are not directly comparable between datasets). The trees shared 15 of 26 rooted clades. Patristic distances were correlated across 27 *Cornus* taxa (Pearson r = 0.845; Spearman ρ = 0.733) but less strongly within the six cornelian-cherry taxa (r = 0.417). Together, the reference plastome and experimentally characterized amplicons provide resources for broader investigation of plastid diversity in *C. mas*, whereas their utility for cultivar discrimination remains to be established.

## Introduction

Cornelian cherry (*Cornus mas* L.) is a Eurasian fruit and ornamental tree valued for its edible fruits, traditional uses, longevity, and horticultural resilience (Weaver 1976; Hosseinpour-Jaghdani et al. 2017; Swanson 2019; Badoni et al. 2024). As the type species of *Cornus*, it also provides an important taxonomic reference for comparative studies within the genus (Ferguson 1966; Murrell 1993). Despite this horticultural and systematic significance, plastid genomic resources for *C. mas* remain limited. A reference plastome can extend the sequence resources available for marker development and comparative analysis, complementing existing studies of genetic diversity in the species (Tonti-Filippini et al. 2017).

Commercial cultivars and selected accessions of *C. mas* differ in fruit morphology, ripening phenology, and biochemical composition, underscoring the value of well-characterized germplasm for cultivation and breeding (Szot et al. 2019; Jurečková et al. 2021; Klymenko et al. 2023; Levon et al. 2024). Studies based on microsatellites (simple sequence repeats; SSRs) have complemented phenotypic evaluations by examining genetic diversity among accessions and cultivars (Wadl et al. 2008, 2010, 2014; Behán et al. 2025). These studies establish a foundation for molecular characterization but do not determine the discriminatory value of the plastid loci evaluated here (Moreau et al. 2024). A complete plastome reference therefore provides an opportunity to develop additional molecular markers and assess their variation directly in documented cultivated material. Earlier comparative work included partial plastid sequences from *C. mas* and demonstrated that plastid-marker informativeness varies among dogwood species (Nowicki et al. 2018). The reference plastome developed here extends those locus-specific resources and enables evaluation of additional candidate regions.

Here, we used *C. mas* ‘Golden Glory’ (R01T07 in the experimental plot in Oak Ridge, TN) to generate a reference plastome (cpDNA) and design six candidate plastid SSR primer pairs for experimental evaluation in a nursery-derived collection. Our objectives were to (i) assemble and annotate a reference *C. mas* plastome; (ii) characterize amplification success and provisional sequence variation within the candidate amplicons, distinguishing variation in the targeted repeat motifs from variation elsewhere in the amplified regions; and (iii) examine the plastid placement of *C. mas* and compare topological relationships and pairwise patristic-distance patterns with a published nuclear species tree, summarizing branch support separately for each tree.

## Materials and Methods

### Plant materials

Leaf material was obtained from a *Cornus mas* collection at Oak Ridge Arboretum, Tennessee, USA (Supplementary Figure SF1), established originally in 2016. Plot archives documented replacement plantings and the addition of ‘Elegant’ in 2017. The study comprised 35 leaf samples representing seven recorded cultivar labels: ‘Aurea’, ‘Elegant’, ‘Golden Glory’, ‘Pioneer’, ‘Sunrise’, ‘Variegated’, and ‘Yellow Fruit’. Available collection records identify nursery sources including Forest Farm Pacifica, One Green World Nursery, and Whitman Farms, although provenance is incomplete for some accessions. Cultivar names are therefore treated as recorded collection labels rather than independently authenticated genetic identities. Approximately 100 mg of dried leaf tissue per sample was frozen in liquid nitrogen and homogenized twice using a Bead Mill 24 (Fisher Scientific, Pittsburgh, Pennsylvania, USA) at 6 m/s for 30 s. DNA was extracted using a sorbitol wash (Jones et al. 2021) followed by a CTAB/chloroform-based protocol (Hilario 2018). DNA concentrations were measured using a Qubit Flex Fluorometer and a Broad-Range dsDNA assay (Fisher Scientific). The collection layout, recorded cultivar labels, and available nursery-source information are summarized in Supplementary Figure SF1 and Supplementary Table ST1.

### High-throughput sequencing, plastome assembly, and annotation

DNA from *C. mas* ‘Golden Glory’ tree R01T07, recorded as originating from Forest Farm Pacifica, Williams, Oregon, USA, was submitted for paired-end whole-genome sequencing using the NovaSeq X Plus platform (2 × 150 bp; Novogene, Sacramento, California, USA). A voucher specimen was deposited in the University of Tennessee Herbarium (TENN-V-0256581). Raw paired-end Illumina reads (2 × 150 bp) were quality-filtered and adapter-trimmed using fastp v0.23.4 (OpenGene, China). We used these pre-processed reads for cpDNA assembly using NOVOWrap v1.32 (Wu et al. 2021). To verify assembly accuracy and estimate sequencing depth, trimmed paired-end reads were mapped back to the circularized plastome assembly using BWA-MEM v0.7.17 (Li 2013) and sorted with SAMtools v1.21 (Danecek et al. 2021), and the resulting alignment was polished with one round of Pilon v1.24 (Walker et al. 2014). The polished assembly was annotated using GeSeq (Tillich et al. 2017), with predictions from the software component annotation methods inspected using the original GBSON and GFF3 outputs. Overlapping alternative predictions were reconciled into a nonredundant candidate inventory while retaining distinct inverted-repeat copies and joined exon structures. Protein-coding models were screened for coding-length divisibility by three, compatible initiation codons under translation table 11, terminal stop codons, and internal stop codons. Competing models and uncertain features were retained separately for review rather than counted as additional genes. The nonredundant inventory (Supplementary Table ST2) was generated by parsing the five-column feature table deposited as Supplementary Data S2. Feature-model counts, unique gene names, and complete genomic copies were tallied separately, and truncated duplicate genes (the IRB *ycf1* fragment) were annotated as pseudogenes.

### Simple Sequence Repeats

The plastome assembly was screened for perfect SSRs using the USDA Imperfect SSR Finder (https://apps.ars.usda.gov/ssr-finder accessed 2026-11-13), with motif lengths of 2–6 bp and a minimum of four repeat units. Mononucleotide repeats were excluded from this screen. For each candidate region, approximately 500 bp of flanking sequence on either side of the repeat was extracted for primer design using PrimerQuest (Integrated DNA Technologies, Coralville, Iowa, USA). Primer pairs were designed to produce amplicons of 200–500 bp with the targeted repeat located approximately centrally; other design parameters were retained at their default settings. Six candidate primer pairs were selected for experimental evaluation (Table 1).

**Table 1.**
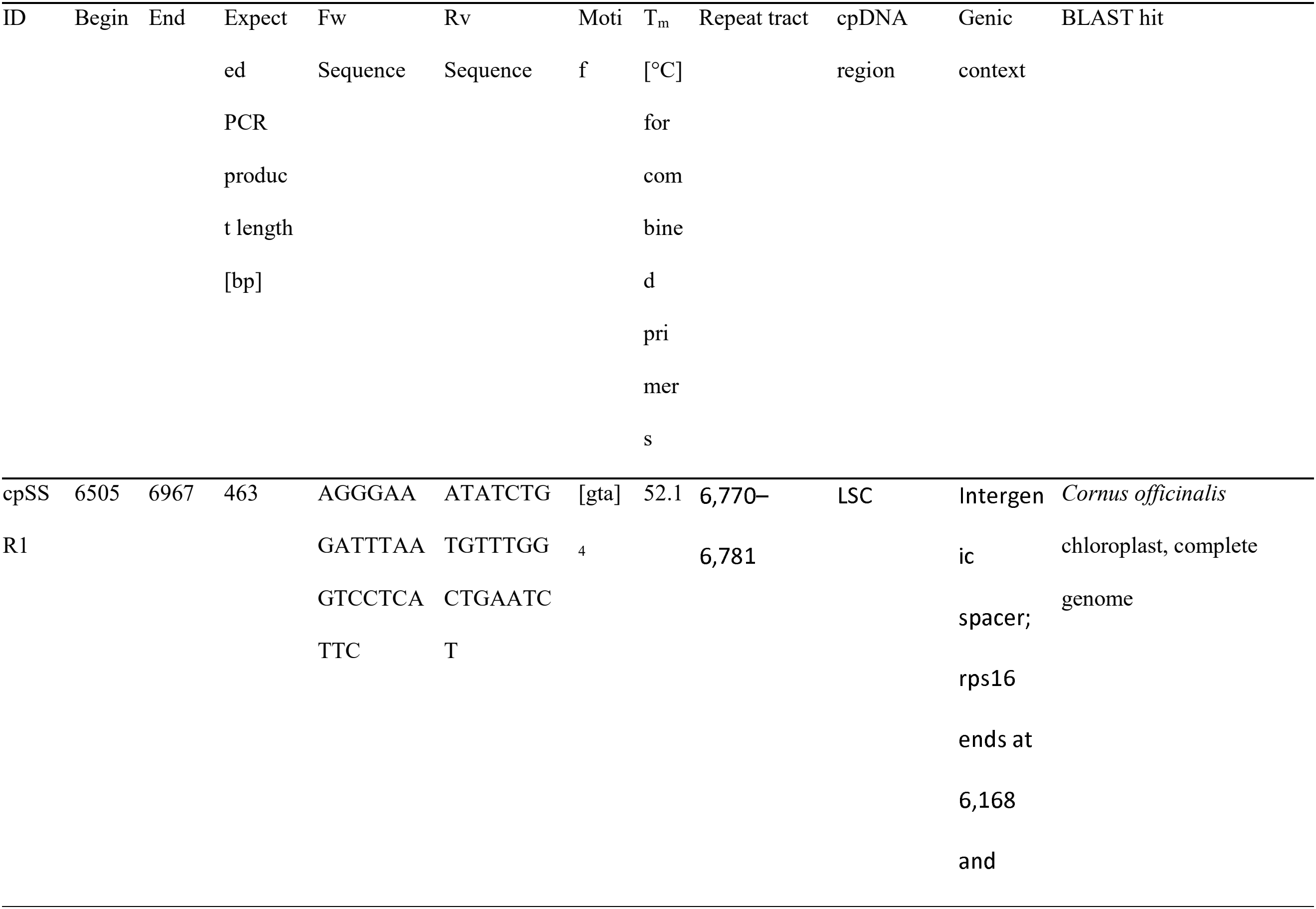
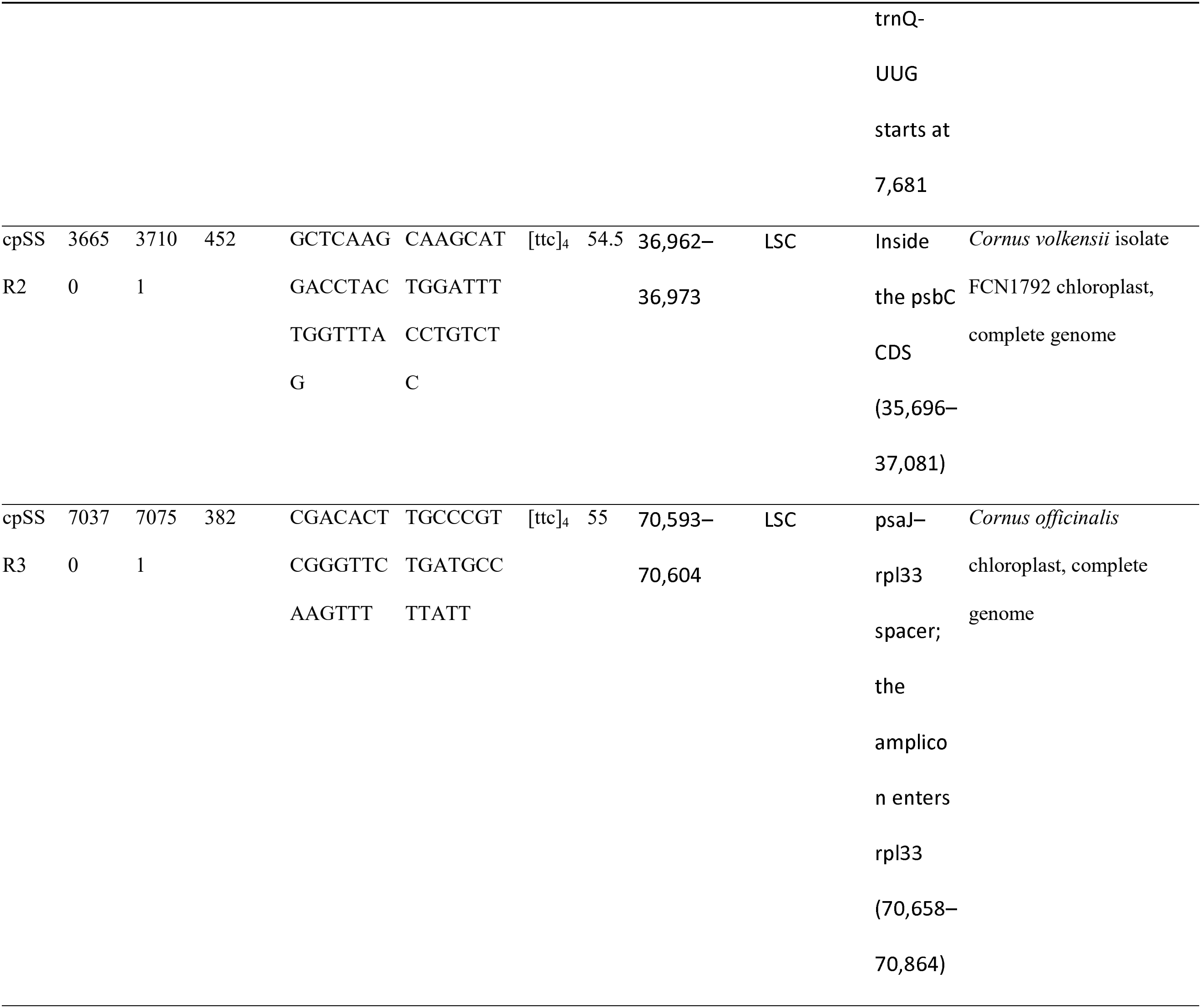
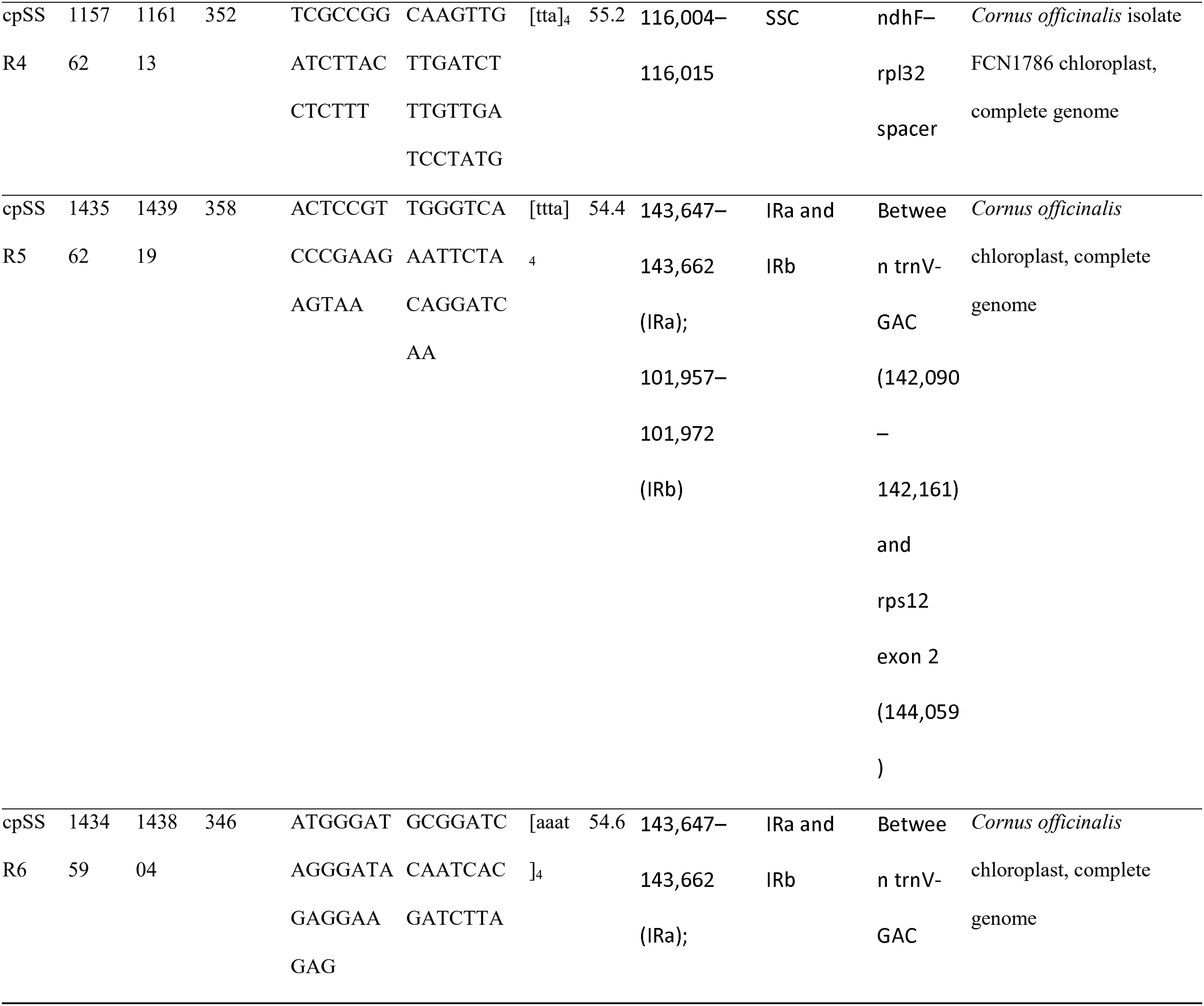
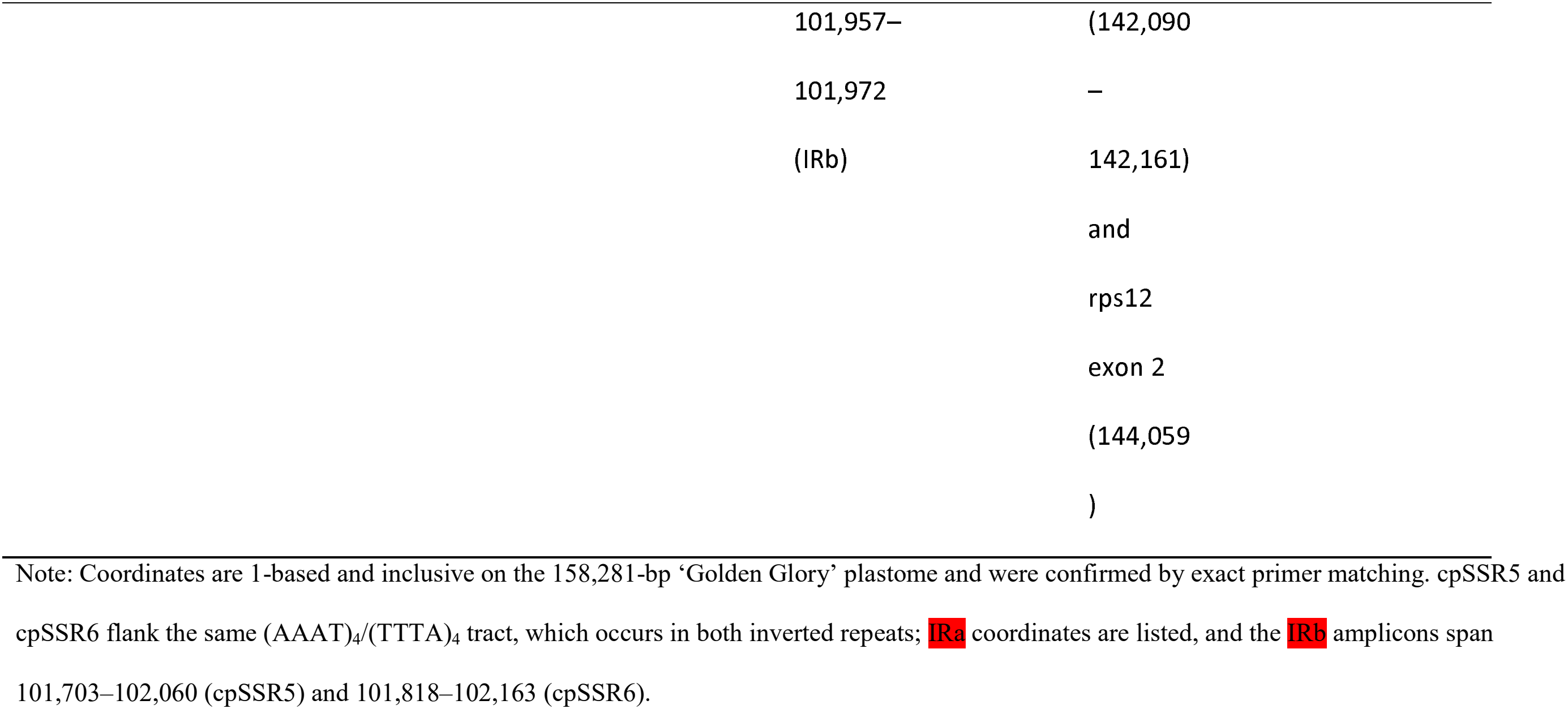
Six candidate plastid SSR primer pairs designed from the *Cornus mas* ‘Golden Glory’ reference plastome with start and end positions, expected PCR product lengths, forward (Fw) and reverse (Rv) primer sequences, repeated motifs, primer melting temperatures, and the most similar BLAST hits. Six primer pairs target five repeat tracts, because cpSSR5 and cpSSR6 flank the same tract.

### PCR reactions and analysis

PCR conditions were optimized using gradient touchdown amplification. The 10 µL reactions contained 5 µL of AccuStart II PCR SuperMix (2×; Quantabio, Beverly, Massachusetts, USA), 1 µM of each primer (final concentration), 1 µL of DNA at 2.5 ng/µL, and water. The final program comprised initial denaturation at 94 °C for 3 min; 10 cycles of denaturation at 94 °C for 20 s, annealing for 30 s beginning at 60 °C and decreasing by 0.6 °C per cycle, and extension at 72 °C for 30 s; followed by 35 cycles of denaturation at 94 °C for 20 s, annealing at 54 °C for 30 s, and extension at 72 °C for 30 s; and a final extension at 72 °C for 4 min. This program applies to all successfully characterized primer pairs. PCR products were visualized and sized using a QIAxcel automated capillary electrophoresis system and ScreenGel v1.6.0.10 software (QIAGEN, Germantown, Maryland, USA), with 15/600-bp alignment markers and a 25–500-bp size marker.

### Sanger sequencing

PCR products selected following capillary-electrophoresis screening were submitted for Sanger sequencing (MCLab, San Francisco, California, USA). Forward and reverse chromatograms were assembled in SeqMan v7.0.0 (DNASTAR, Madison, Wisconsin, USA). Each assembly was inspected against the chromatograms and manually edited to remove low-quality terminal regions and resolve base-call discrepancies, and only these edited consensus sequences were used for alignment. Consensus sequences were aligned separately for each locus using CLUSTALW implemented in BioEdit v7.2.5 (Hall et al. 2011). Alignments were examined for variation in both the targeted SSR motifs and the surrounding amplicon sequences. Length variants were recorded as observations in the sequenced individuals; the cpSSR1 26-bp duplication, seen in a single tree, was not independently confirmed by repeat amplification or internal-primer sequencing.

### Plastid phylogenetic inference and nuclear–plastid comparison

The nuclear comparison used the ASTRAL-III species tree of Thomas et al. (2021; bot2020_250boot.main.tre, github.com/shawnkt/Cornales353). Their study analyzed Angiosperms353 nuclear loci across 158 samples representing Cornales and outgroups, inferred maximum-likelihood gene trees, and estimated a summary-coalescent species tree. Multilocus bootstrap support was assessed using 250 replicates. Their raw- and trimmed-alignment analyses recovered the same species-tree topology, and the authors selected the raw-alignment result for presentation. The sample-level tree was reduced to one sample per species using a sample-identifier-to-species lookup (Supplementary Data S1) and pruned to the taxa shared with our plastid dataset. Internal branch lengths (coalescent units) were summed where samples collapsed to species. The source tree has no terminal branch lengths, so terminal branches were set to zero. Support values are the multilocus bootstrap percentages of the source tree (Supplementary Code SC2). They were transferred through a support-only mapping of one topology-consistent sample per species (Supplementary Data S1), and the pruned source topology was verified to be identical to the species-level tree used here. Nuclear and plastid sequences were not obtained from the same individuals, and the original sample choices could not be recovered. Species matching therefore does not imply matching individuals or populations. *Cornus alba* was represented by sample 127, which is labelled “alba/sericea” in Appendix S1 of Thomas et al. (2021); this was the only candidate for that species.

Plastome sequences representing 30 *Cornus* taxa (including the *C. mas* plastome generated here; GenBank accessions in Supplementary Table ST3; Supplementary Data S1) and the outgroup *Alangium kurzii* were aligned using MAFFT (Katoh & Standley 2013), with sequence direction adjusted relative to the first sequence and other parameters retained at their default settings. The alignment comprised 166,186 columns. A neighbor-joining tree was inferred using the MAFFT online tree-building utility with Jukes–Cantor distances calculated from 145,727 positions containing unambiguous nucleotides in every sequence. Branch support was re-estimated in R (ape::boot.phylo) with 1,000 bootstrap replicates, using neighbor-joining on Jukes–Cantor distances with complete deletion of columns containing gaps or ambiguity (seed 20261214). Neighbor-joining on the full alignment in R reproduced the original topology. The original topology and branch lengths were retained, and only the support values were replaced.

The nuclear and plastid trees were processed in R v4.4.0 using ape v5.8-1 (Paradis and Schliep 2019; R Core Team 2024). Taxa were matched directly by species label, and both trees were pruned to 28 shared taxa, comprising 27 *Cornus* taxa and *A. kurzii*. The plastid-only taxa *C. bretschneideri*, *C. austrosinensis*, and *C. sunhangii* were excluded from this comparison. Both trees were rooted using *A. kurzii*. Support values were attached to clades (taxon sets) so they remained with the same clade after pruning and rooting. Where pruning collapsed a node, the label of the more terminal node was retained. Nuclear (multilocus) and plastid (single non-recombining locus) bootstrap values are different quantities and were not compared quantitatively.

For visualization, the source topologies were converted directly to dendrograms without hierarchical reclustering (Wilkinson and Davy 2018). Terminal nodes were assigned height zero, and internal nodes were assigned a height one unit above their tallest child. These artificial heights represented only the branching hierarchy, not evolutionary distances. Dendextend v1.19.1 (Galili 2015) was used to color common subtrees and optimize tip alignment using the step2side algorithm (Supplementary Code SC1). Rooted clade memberships and taxon labels were verified after conversion, untangling, and styling. Entanglement quantified layout alignment, whereas topological agreement was summarized by shared and dataset-specific nontrivial rooted clades. A nontrivial rooted clade was defined as a descendant-taxon set containing more than one but fewer than all sampled taxa.

Pairwise patristic distances were calculated from the original branch-length-bearing trees using ape::cophenetic.phylo(). Distance matrices were ordered identically by taxon name, and Pearson correlations were calculated between corresponding upper-triangular entries. Analyses included all 28 shared taxa and, separately, the 27 *Cornus* taxa. Permutation reference distributions were generated using 10,000 simultaneous row-and-column permutations of the plastid matrix. The outgroup was held fixed in the full comparison, whereas all taxon identities were permuted in the ingroup-only comparison. For the positive-association test, Monte Carlo p-values were calculated as (b + 1) / (10,000 + 1), where b was the number of permuted correlations at least as large as the observed correlation. The 2.5th and 97.5th percentiles summarized the permutation reference distributions.

Sensitivity analyses repeated the correlations using Spearman’s rank correlation, within morphological groups, and with each *Cornus* taxon omitted in turn. They also set all zero-length nuclear terminal branches to one. These analyses were descriptive and were not tested against permutation distributions.

## Results

### Summary of cpDNA

Illumina sequencing of *C. mas* ‘Golden Glory’ (R01T07) provided reads for assembly of a 158,281-bp plastome with 37.65% GC content. NOVOWrap produced two alternative configurations of identical length, with swapped placement of the inverted repeats only. Read mapping yielded a mean plastome sequencing depth of 11,078.3× (median 11,123.0×; range 774–30,432×), whereas one round of Pilon polishing introduced no nucleotide changes relative to the selected assembly.

The assembly exhibited a quadripartite structure, with a large single-copy region annotated at positions 1–87,340 and two inverted repeats at positions 87,341–113,486 and 132,136–158,281, each spanning 26,146 bp (Figure 1). The intervening small single-copy region was annotated at positions 113,487–132,135. GeSeq predictions represented the major plastid functional groups, including photosynthesis, electron transport, ATP synthesis, transcription, and translation. All eleven *ndh* genes (*ndhA*–*ndhK*) were represented, and *ndhC* was supported by blatX, HMMER, and CHLOE at the same genomic interval. Four rRNA types (*rrn16*, *rrn23*, *rrn4.5*, and *rrn5*) were represented by two copies each.

**Figure 1.**
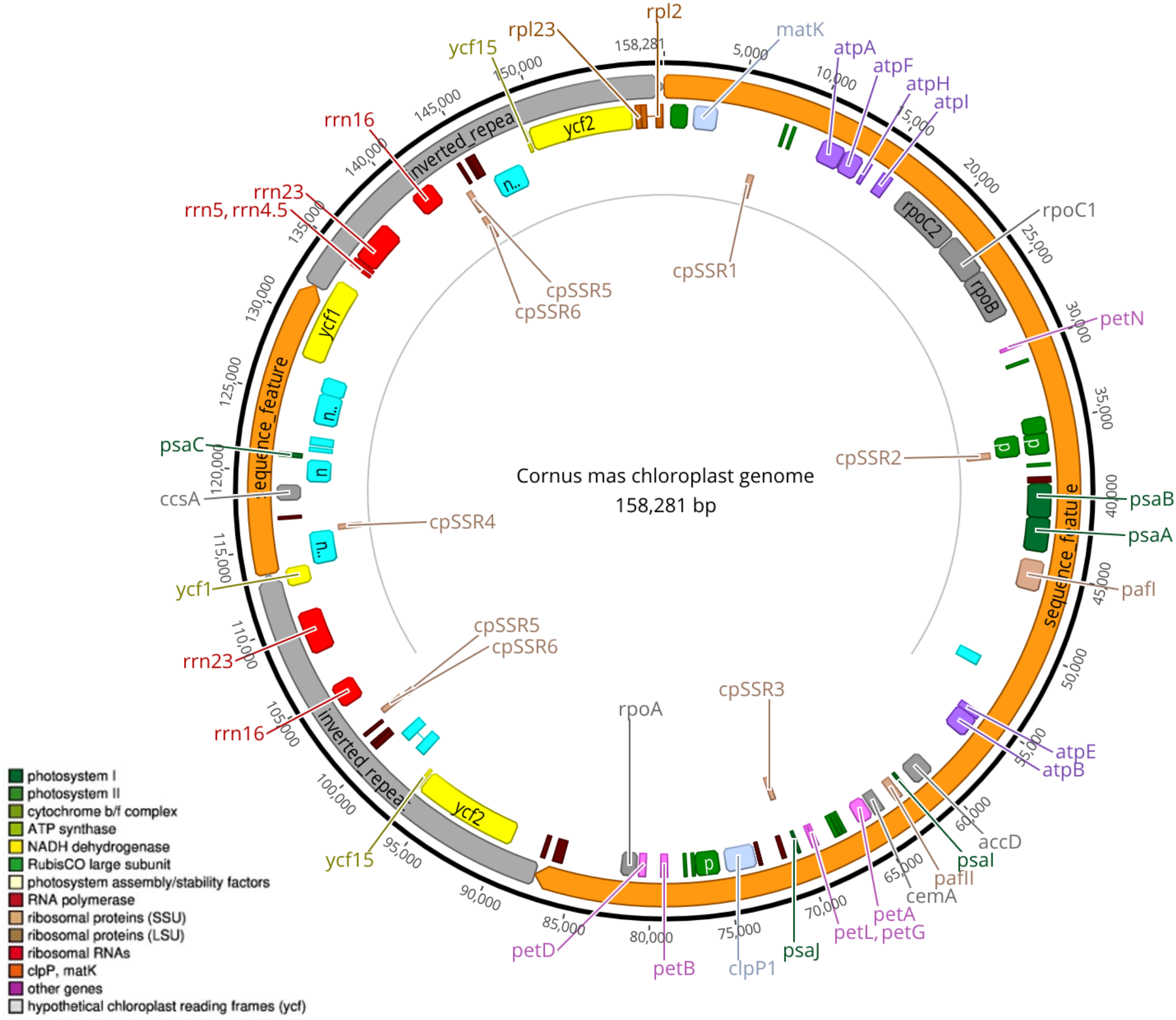
Reference plastome map of *Cornus mas* ‘Golden Glory’ (R01T07), showing annotated features, the large single-copy and small single-copy regions, the inverted repeats, and six candidate plastid SSR amplicon regions. Candidate regions cpSSR1–3 occur in the large single-copy region and cpSSR4 in the small single-copy region. The cpSSR5 and cpSSR6 regions each have corresponding annotations in both inverted repeats; Table 1 lists the coordinates of one copy of each region.

Reconciliation of the annotation predictions produced a final curated inventory of 113 unique gene names (79 protein-coding, 30 tRNA, and four rRNA; Supplementary Table ST2). At the feature-model level, the deposited feature table contained 131 gene features, of which 18 duplicate a gene name (six CDS, seven tRNA, and four rRNA models duplicated between the inverted repeats, plus the truncated *ycf1* pseudogene). These comprised 85 intact CDS models (including *ndhD*, which utilizes an ACG RNA-editing initiation codon), 37 tRNA loci, eight rRNA loci, and one pseudogene. The six duplicated CDS models are *ndhB*, *rpl2*, *rpl23*, *rps7*, *rps12*, and *ycf2*. The two trans-spliced *rps12* CDS models share the same first exon in the LSC and therefore do not represent two independent complete genomic copies.

Four additional candidate feature models were resolved during manual curation: a partial *psaM* prediction (lacking a compatible initiation codon and terminal stop codon) and two *ycf15* predictions (containing internal stop codons) were removed as nonfunctional or artifactual predictions, whereas the truncated *ycf1* copy spanning the IRB/SSC junction (positions 112,373–113,593) was annotated as a pseudogene, complementing the full-length *ycf1* CDS at the SSC/IRA boundary (positions 127,661–133,249).

### cpSSR Capillary Electrophoresis and Sanger Sequencing Polymorphisms

Sequence records were available for all six candidate amplicon regions, although representation differed substantially among loci, including two overlapping primer pairs (cpSSR5 and cpSSR6) flanking the same tetranucleotide tract, which is present in both inverted repeats (Table 1). Usable consensus sequences were obtained from 11, 17, 20, 21, 5, and 3 trees for cpSSR1–6, respectively (Supplementary Table ST1); for the remaining amplified trees, assembly failed and single reads were unusable (multiple peaks or low peak heights). Apparent product-size differences detected during capillary-electrophoresis screening did not correspond to length variation in the expected SSR motifs, as seen in the sequence alignments (Fig. 2). Sequence variation was instead detected elsewhere in two amplicons.

**Figure 2.**
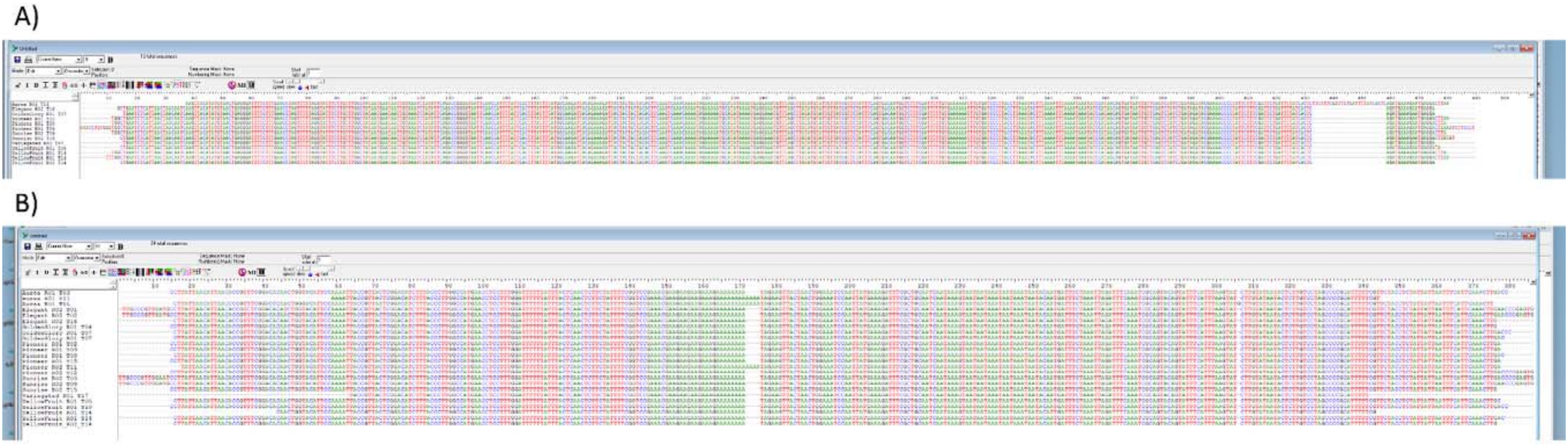
Sequence alignments illustrating length differences in two plastid amplicons from *Cornus mas*. (A) A putative 26-bp duplication in the cpSSR1 sequence from accession ‘Aurea’ R01T11. (B) A 4-bp length difference in an A-rich homopolymer tract within cpSSR3, observed in accessions ‘Aurea’ R01T11, ‘Aurea’ R01T16, and ‘Pioneer’ R02T11. Accession identifiers distinguish individual sampled trees (Supplementary Figure SF1); cultivar names represent collection labels, not authenticated identities.

In cpSSR1, one of 11 sequenced trees (‘Aurea’, R01T11) carried a 26-bp tandem duplication (plastome positions 6,536–6,561) in the Sanger consensus. In cpSSR3, a poly-T tract adjacent to the (TTC)_4_ repeat (positions 70,583–70,590; read as poly-A in the Sanger orientation) was four nucleotides longer in three of 20 sequenced trees: two ‘Aurea’ trees (R01T11, R01T16) and one ‘Pioneer’ tree (R02T11) in the Sanger consensus (Figure 2). These observations distinguish conservation of the targeted repeat motifs from variation in the surrounding amplified regions.

### Phylogenetic analyses and comparison with nuclear-based phylogeny

The plastome alignment contained 166,186 columns across 30 *Cornus* taxa and the outgroup *Alangium kurzii*. Of these, 145,727 positions contained unambiguous nucleotides in every sequence and were retained for distance-based tree inference. This subset comprised 131,810 constant and 13,917 variable sites, including 8,522 parsimony-informative sites.

The plastid neighbor-joining phylogeny (Jukes–Cantor distances) recovered *C. mas* and *C. officinalis* as sister taxa with 100% bootstrap support (1,000 replicates), and the nuclear tree recovered the same pair (multilocus bootstrap 100%). Both trees grouped this pair with *C. eydeana* and then *C. chinensis*. Support for the *C. eydeana* + (*C. mas*, *C. officinalis*) clade was 100% in the plastid tree but 44.4% in the nuclear tree. Following pruning to the shared taxa, each tree contained 26 nontrivial rooted clades, of which 15 were shared. Eleven clades occurred only in the nuclear tree and eleven only in the plastid tree, giving a rooted clade symmetric difference of 22. These counts included the shared clade comprising all 27 *Cornus* taxa.

Most clades were strongly supported. The 14 shared clades with plastid support values ranged from 97 to 100% (median 100%). In the nuclear tree, 14 of the 15 shared clades had 100% support, the exception being *C. eydeana* + (*C. mas*, *C. officinalis*) at 44.4%. Ten of the 11 nuclear-only clades had at least 99% support, the exception being *C. alba* + *C. sericea* (42.4%). Nine of the 11 plastid-only clades had at least 96% support; the two with lower support were *C. capitata* + *C. hongkongensis* + *C. multinervosa* (39%) and *C. sessilis* + *C. volkensii* (80%).

Several differences were localized to clades recovered in only one tree (Figure 3). The plastid tree united *C. alba* with *C. macrophylla* (100%), whereas the nuclear tree united *C. alba* with *C. sericea* (42.4%) and placed *C. macrophylla* with *C. wilsoniana* + (*C. sanguinea*, *C. walteri*) (100%). The nuclear tree united *C. elliptica* with *C. hongkongensis* (100%), whereas the plastid tree united *C. elliptica* with *C. kousa* (100%). The plastid tree also recovered a *C. sessilis*–*C. volkensii* pair (80%) that was absent from the nuclear topology. Differences involving *C. alba*, *C. elliptica*, and *C. hongkongensis* should be interpreted cautiously because their nuclear representatives are ambiguously labeled or have several candidate specimens in Thomas et al. (2021). Nuclear and plastid sequences were also not obtained from the same individuals.

**Figure 3.**
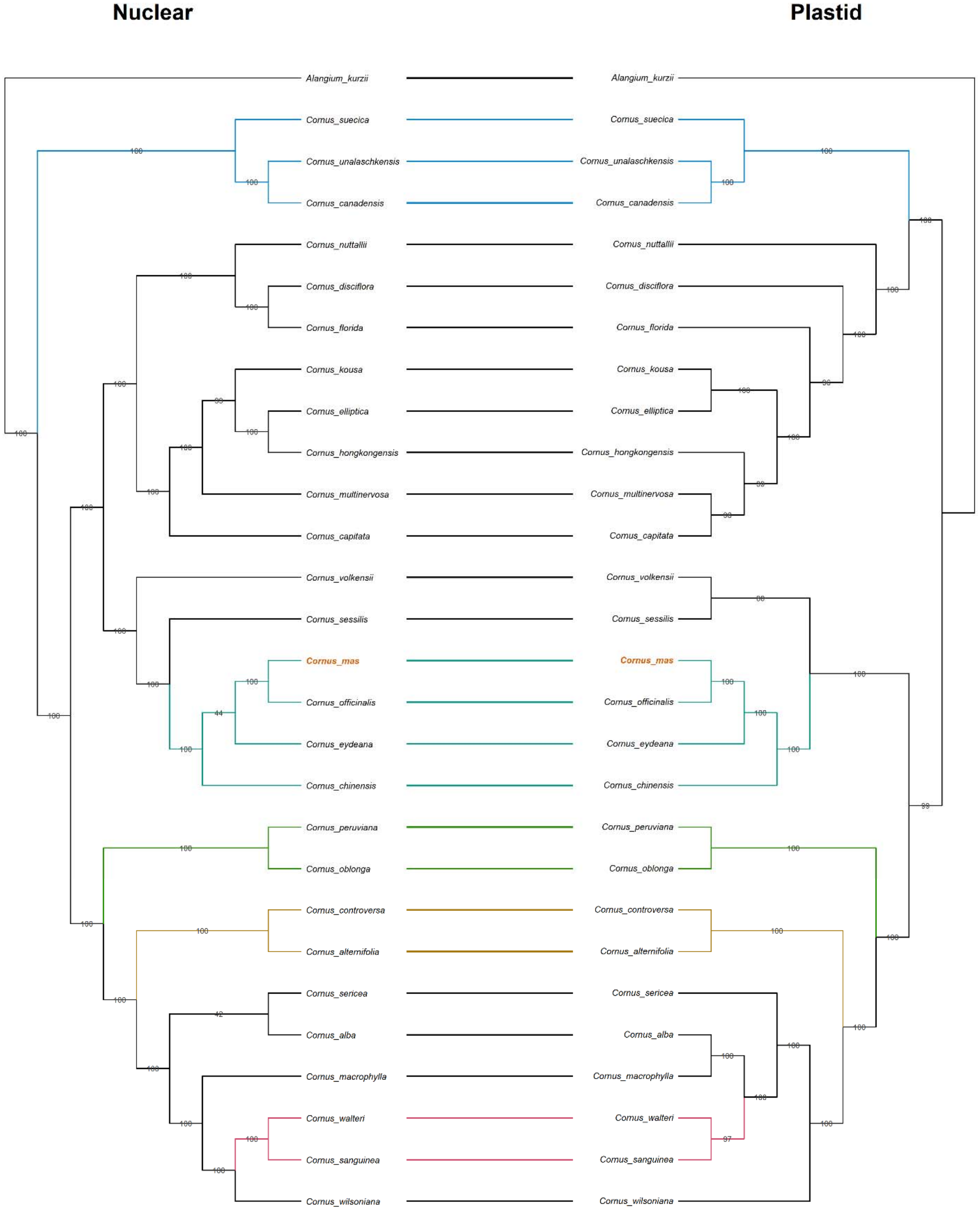
Topology-only tanglegram comparing nuclear and plastid relationships for 27 *Cornus* taxa and the outgroup *Alangium kurzii*. The nuclear tree is the ASTRAL species tree of Thomas et al. (2021), reduced to species level and pruned to shared taxa. The plastid tree is a Jukes–Cantor neighbor-joining tree inferred in this study. Lines connect species-level matches, which need not be the same individuals. Colors mark common subtrees identified by dendextend, and black connectors link taxa outside those subtrees; they do not by themselves indicate conflicting placement. Branch numbers show bootstrap support: plastid, 1,000 neighbor-joining replicates; nuclear, 250 ASTRAL multilocus bootstrap replicates, transferred through a support-only sample mapping. These are different quantities and are not directly comparable. Original topologies were retained during dendrogram conversion and node rotation. Horizontal dimensions are artificial hierarchy heights, not evolutionary distances. The absence of connector crossings reflects compatible tip ordering, not identical relationships.

Original-tree patristic distances were strongly positively correlated across all 28 shared taxa (Pearson’s r = 0.872; 378 pairs). The observed correlation exceeded the 95% permutation reference range obtained with the outgroup held fixed (0.199–0.363; Monte Carlo p = 9.999 × 10□□). The association remained strong when the outgroup was excluded (27 taxa, 351 pairs; r = 0.845; 95% permutation reference range −0.100–0.124; p = 9.999 × 10□□). No permuted correlation equaled or exceeded the observed correlation in either positive-association test. Spearman correlations were comparably lower (ρ = 0.785 and 0.733, respectively). Node rotation reduced layout entanglement from 0.478 to zero without changing either topology. The nuclear tree lacked terminal branch lengths, which were set to zero in the main analysis; setting them to one instead increased every pairwise nuclear distance by exactly 2 and left both Pearson correlations unchanged. The association was heterogeneous among morphological groups (Pearson r = 0.867, 0.608, and 0.417 within the blue/white-fruited, big-bracted, and cornelian-cherry groups, respectively). Omitting any single *Cornus* taxon changed the overall correlation only between 0.835 and 0.853.

## Discussion

### cpDNA of Cornus mas

The plastome of *C. mas* ‘Golden Glory’ provides a reference sequence for marker development and comparative analysis in the type species of *Cornus* (Ferguson 1966; Murrell 1993). The cpDNA size and quadripartite organization are consistent with the general plastome architecture reported for other members of the genus (Maréchal and Brisson 2010; Lu et al. 2021; Liu et al. 2024). The principal contribution of this resource is a reference toolkit in which candidate markers, repeat motifs, and additional amplicon variants can be located and evaluated. Reconciliation of the original annotation outputs also distinguishes gene content from the number of automated feature predictions. Multiple methods may annotate the same locus, whereas intron-containing and trans-spliced genes require joined feature representations rather than simple genomic spans. Our curated inventory therefore provides an explicit basis for reporting unique gene names, RNA loci, and CDS models separately (Clark et al. 2016).

The horticultural diversity documented among *C. mas* cultivars provides a practical motivation for extending related molecular resources, but it does not establish that cpDNA variants distinguish those cultivars or underlie their phenotypic differences. Existing SSR-based diversity studies provide complementary context for future integration of nuclear and plastid data (Wadl et al. 2014; Behán et al. 2025). Here, the reference plastome supports that next stage by enabling direct assessment of candidate plastid regions in documented cultivated accessions.

### Marker performance and implications for germplasm characterization

The marker evaluation distinguished amplification success from sequence polymorphism. The targeted SSR motifs were invariant among the sequences evaluated, whereas length differences were observed elsewhere in the cpSSR1 and cpSSR3 amplicons. Thus, successful amplification of an SSR-containing region did not necessarily yield a polymorphic targeted repeat (García et al. 2018). Sequence recovery was uneven across loci, with failures concentrated at cpSSR6, so the number of trees successfully tested differs among markers.

The 26-bp duplication in cpSSR1 remains unconfirmed and may be an assembly artifact. It requires chromatogram review and independent confirmation by PCR or internal primers. The 4-bp length difference in an A-rich homopolymer in cpSSR3 is also provisional. Both observations show that fragment-length variation can originate outside the repeat selected during marker development (Pérez-Jiménez et al. 2013), and that sequence confirmation is necessary before a size difference is interpreted as an SSR repeat-number difference. Marker-dependent resolution has also been demonstrated in other dogwoods. A four-site plastid chlorotyping panel assigned all tested *C. kousa* samples to one chlorotype, whereas expansion to twelve sites distinguished nine chlorotypes (Nowicki et al. 2018). Together, these observations distinguish invariance of selected markers from an absence of plastid variation (Chen et al. 2022). All five targeted tracts were only 12–16 bp long, and the observed homopolymer variation lies in a mononucleotide class excluded from the SSR search (motifs of 2–6 bp, at least four repeats). Future screens should include A/T mononucleotide tracts, confirmed on both strands, because homopolymer lengths are error-prone in Sanger data. These variants should not be treated as validated cultivar markers.

Historical plot plans and nursery records provide a useful framework for evaluating these variants, but recorded cultivar labels are not equivalent to independent genetic authentication. The occurrence of a variant in an individual tree must therefore be distinguished from fixation within a named cultivar. Comparisons among independently sampled trees carrying the same label, particularly those obtained from different nursery sources, will be needed to assess within-label consistency and between-label discrimination (Pokhrel et al. 2026).

The limited number of loci, uneven sequence coverage among accessions, and restricted collection sampling do not establish the extent or geographic distribution of plastid diversity in the species. Broader sampling and complementary nuclear data will be needed to assess whether confirmed plastid variants distinguish accessions, correspond to provenance groups, or provide information beyond existing marker resources (Wadl et al. 2014; Nowicki et al. 2018; Behán et al. 2025).

### Plastid placement and the scope of cytonuclear comparison

The nuclear and plastid trees agreed on the sister relationship of *C. mas* and *C. officinalis* (100% support in both) and on their successive grouping with *C. eydeana* and *C. chinensis*. Support for the *C. eydeana* + (*C. mas*, *C. officinalis*) clade was 100% in the plastid tree but 44.4% in the nuclear tree. Agreement extended beyond this focal lineage, since the trees shared 15 of their 26 nontrivial rooted clades. Several localized relationships nonetheless differed, including pairings involving *C. alba*, *C. macrophylla*, *C. elliptica*, and *C. kousa*. Most of these were well supported in the tree that recovered them, and the plastid *C. sessilis*–*C. volkensii* pair (80%) was moderately supported. The nuclear *C. alba* + *C. sericea* pair (42.4%) and the plastid *C. capitata* + *C. hongkongensis* + *C. multinervosa* clade (39%) were not. These observations distinguish agreement in some nested relationships from complete topological concordance.

Nuclear and plastid patristic distances were strongly associated across the 28 shared taxa and across the 27 *Cornus* taxa when the outgroup was excluded. The association was heterogeneous among morphological groups and weakest within the cornelian cherries, which is consistent with its being driven largely by deep, between-group distances. High distance correlation also coexisted with dataset-specific clades, so distance association and topological identity are complementary descriptors. The comparison remains exploratory. Nuclear internal branch lengths (coalescent units) and plastid sequence distances come from different inference frameworks. Replacing uniformly zero nuclear terminal branches with unit-length branches shifted every pairwise distance by a constant and left the Pearson correlations unchanged. The correlations should not be read as agreement in divergence times or substitution rates. Plastid support (whole-plastome neighbor-joining bootstrap, treated as a single non-recombining locus; 1,000 replicates) and nuclear support (ASTRAL multilocus bootstrap, 250 replicates) are different quantities, and unshared clades should not be treated as supported biological conflict on that basis alone. The nuclear and plastid representatives of a species were not paired individuals, and the nuclear sample chosen for some species (for example, *C. alba*) is ambiguous, and the nuclear *C. mas* representative (Appendix S1) is not ‘Golden Glory’. Specimen identity should therefore not be inferred from the species-level match.

Previous phylogenomic studies provide a context for investigating hybridization and complex evolutionary histories in *Cornus* (Xiang et al. 2006; Gawrońska et al. 2019; Du et al. 2022; Sun et al. 2025). However, the present comparison does not distinguish incomplete lineage sorting, introgression, plastid capture, or phylogenetic estimation error (Chung et al. 2023). Its principal value is to identify shared relationships and candidate discrepancies for subsequent analyses incorporating gene-tree concordance, taxon sampling matched to individuals, and additional genomic evidence.

### Future research

Future work will evaluate the observed plastid variants in geographically broader and independently authenticated *C. mas* germplasm. A first priority is to confirm them by independent sequencing and to determine their consistency among trees sharing cultivar labels and their distribution among nursery sources and provenance groups. Integrating plastid and/or mitochondrial haplotypes with nuclear genotypes will allow assessment of whether cytoplasmic variation corresponds to cultivar identity, collection history, or nuclear population structure. Cross-species amplification and comparison with mitochondrial markers represent additional applications to test, rather than demonstrated capabilities of the present panel (Wadl et al. 2010).

The *C. mas* ‘Golden Glory’ plastome provides a coordinate reference for comparative analyses and marker development. Evaluation of the candidate amplicons identified sequence differences that warrant confirmation and further testing in authenticated germplasm. Together, these resources support broader assessment of plastid diversity while defining the current limits of cultivar discrimination.

## Supplementary data legends

**Supplementary Table ST1. Sample information and marker-analysis outcomes for *Cornus mas* trees included in this study.** Tree identifiers link sampled individuals to recorded cultivar labels and available nursery-source information. Amplification success and availability of usable consensus sequences are reported separately for each locus. Cultivar names represent collection labels rather than independently authenticated identities.

**Supplementary Table ST2. Feature inventory parsed directly from the deposited NCBI feature table (Cornus_mas_Contig1_pilon.tbl)**. The table lists 131 gene features representing 113 unique gene names (18 names occur in more than one copy), 86 CDS, 37 tRNA, and 8 rRNA features, plus 25 intron features, the large and small single-copy region annotations, and the two inverted repeats. Coordinates are 1-based; joined intervals are shown in the order listed in the feature table, and start > end indicates the minus strand. Features were not curated beyond the submitted annotation; annotation sources and alternative gene models are not tabulated.

**Supplementary Data S1. Full plastome alignment; original and 1,000-replicate neighbor-joining plastid trees; the source nuclear tree (bot2020_250boot.main.tre) and supplied nuclear tree; the sample-identifier-to-species lookup, candidate-representative table, and support-only tip mapping (specimen selection unverified); shared-taxon rooted trees; taxon-matching audit; file checksums; and software-session information.**

**Supplementary Data S2. Plastome reference sequence and curated five-column annotation feature table.** The sequence and feature table use matching identifiers and coordinate conventions and incorporate resolved gene, *trans*-spliced, and pseudogene annotations validated for GenBank submission. **Supplementary Data S3. Nuclear–plastid comparison outputs.** Worksheets contain taxon matching, shared and dataset-specific rooted clades, topology-preservation checks, descriptive comparison statistics, original-tree patristic-distance matrices, and results of 10,000 taxon-label permutations for the full-taxon and ingroup-only comparisons. The README defines the counting conventions, distinguishes layout statistics from phylogenetic comparisons, and identifies exploratory outputs not used for the principal manuscript conclusions. Outputs also include rooted clade comparisons with plastid and nuclear support values, support summaries, Spearman, within-group, leave-one-out, and terminal-branch sensitivity results, and the review report. Within-group correlations use group assignments that require literature verification and are descriptive only.

**Supplementary Figure SF1. : Provenance of *Cornus mas* trees maintained at Oak Ridge Arboretum, Tennessee, USA.** Aerial view of the plot field (GoogleMaps, 2026-10-14) with default North setting facing upwards. Boxed and bolded ‘Golden Glory’ cultivar was the tree used for Illumina sequencing. Tree providers: Forest Farm Pacifica 14643 Water Gap Rd, Williams, OR 97544 (541) 846-7269 ‘Aurea’, Golden Glory’, ‘Sunrise’, ‘Variegated’, Yellow Fruit’; One Green World Nursery 6469 SE 134th Ave, Portland, OR 97236 (877) 353-4028 ‘Elegant’, ‘Pioneer’, ‘Red Star’, ‘Sunrise’; Whitman Farms 9527, 3995 Gibson Rd NW, Salem, OR 97304 (503) 585-8728 ‘Aurea’, ‘Pioneer’ Root Control Bags. Some cultivars lack provenance.

**Supplementary Code SC1.** R script (R v4.4.0; ape v5.8-1, dendextend v1.19.1, ggplot2 v4.0.3, dplyr v1.1.4, readxl) for the nuclear–plastid comparison. The script matches taxa by species label and prunes both trees to the 28 shared taxa (27 *Cornus* taxa and the outgroup *Alangium kurzii*). It roots both trees on *A. kurzii* and converts the source topologies directly to dendrograms without reclustering. It optimizes tip alignment (step2side) and verifies that rooted clade memberships and taxon labels are unchanged after conversion and rotation. It draws the tanglegram and the support-labelled trees. It transfers nuclear multilocus bootstrap support (250 replicates; Thomas et al. 2021) from the source tree through a support-only tip mapping (specimen selection unverified) and attaches plastid neighbor-joining bootstrap support (1,000 replicates; see SC2) to clades by taxon set. It tabulates shared and dataset-specific rooted clades with their support. It calculates patristic-distance correlations from the original supplied branch lengths, with 10,000 permutations (outgroup fixed in the 28-taxon comparison; all taxa permuted in the 27-taxon *Cornus* comparison). It also runs descriptive sensitivity analyses (Spearman, within-group, leave-one-out, and nuclear terminal branches set to one) and generates a review report, session information, and checksums. Dendrogram heights are artificial, and entanglement is a layout statistic. Support from the two trees is not directly comparable. Nuclear and plastid representatives are not paired individuals.

**Supplementary Code SC2.** R script for plastid neighbor-joining bootstrap support (R v4.4.0; ape v5.8-1). It reads the plastome alignment (166,186 columns, 31 taxa) and recomputes alignment statistics (145,727 complete columns; 131,810 constant; 13,917 variable; 8,522 parsimony-informative). It infers a Jukes–Cantor neighbor-joining tree from the complete columns and checks that the topology matches the original tree. It then runs 1,000 bootstrap replicates (ape::boot.phylo) and writes the original topology and branch lengths with the new support labels (pt_Cornus_Phylo_NJ1000.nwk), leaving the root node unlabeled. Bootstrap values are single-locus support for the neighbor-joining tree.

## Ethical statement

This study did not involve human participants or vertebrate animals. Plant leaf tissue was collected from living accessions maintained at the University of Tennessee Arboretum (Oak Ridge, Tennessee, USA) with institutional permission, and a voucher specimen was deposited in the University of Tennessee Herbarium (TENN-V-0256581).

## Data availability statement

BioProject identifier: PRJNA1312878. The plastome nucleotide accession and associated annotation accession details will be added following completion of the GenBank submission. The reference sequence, curated annotation inventory, and finalized five-column feature table are provided with the supplementary materials. Raw reads, the plastome sequence and annotation, and the Sanger sequences will be deposited under BioProject PRJNA1312878. Alignments, trees, outputs, and code are provided as Supplementary Data S1–S3 and Code S1.

## Authors’ contributions

**Robert K. Pawlak:** Investigation, Methodology, Validation, Visualization, Writing – original draft, Writing – review & editing. **Darrell D. Hensley:** Resources, Writing – review & editing. **Ilker Büyük:** Conceptualization, Investigation, Writing – review & editing. **Ryan D. Kuster:** Data curation, Formal analysis, Software, Writing – review & editing. **Margaret E. Staton:** Formal analysis, Supervision, Writing – review & editing. **Marcin Nowicki:** Conceptualization, Funding acquisition, Project administration, Resources, Supervision, Validation, Visualization, Writing – original draft, Writing – review & editing.

## Conflict of interest statement

The authors declare that they have no known competing financial interests or personal relationships that could have appeared to influence the work reported in this paper.

## Funding

This work was supported by the University of Tennessee, Knoxville (UTK) Office of Research, Innovation & Economic Development (ORIED) and the Institute for a Secure and Sustainable Environment (ISSE) through the Energy and Environment Gateway—Funding for FY 2026 program (project title: *“From Forests to Farms: Unlocking the Climate Resilience Potential of Cornelian Cherry”*; PIs: Marcin Nowicki, Margaret E. Staton, Ilker Buyuk), by the USDA Agricultural Research Service (58-6062-6; PIs: Marcin Nowicki, Margaret E. Staton), and by the Tennessee Department of Agriculture, Specialty Crop Block Grant (2016-2018; PI: Darrell Hensley). Undergraduate research support for Robert K. Pawlak was provided by the University of Tennessee, Knoxville Undergraduate Research Fund / Scholarly Development Grant programs (2025–2026). Open access publication fees were partially supported by the University of Tennessee, Knoxville Libraries.

Publication of this research was supported by the University of Tennessee, Knoxville Open Publishing Support Fund.

## Declaration of generative AI and AI-assisted technologies in the writing process

During the preparation of this work, the authors used a generative AI language model (Google) solely to improve language clarity, readability, and formatting. After using this tool, the authors reviewed and edited the content as needed and take full responsibility for the content of the published article.

## Notes

### Competing Interest Statement

The authors have declared no competing interest.

