## Supplementary Figure SF1 for "(Cornelian) Cherry on Top: A Reference Plastome and Plastid Marker Characterization in *Cornus mas*"

### Slide 1
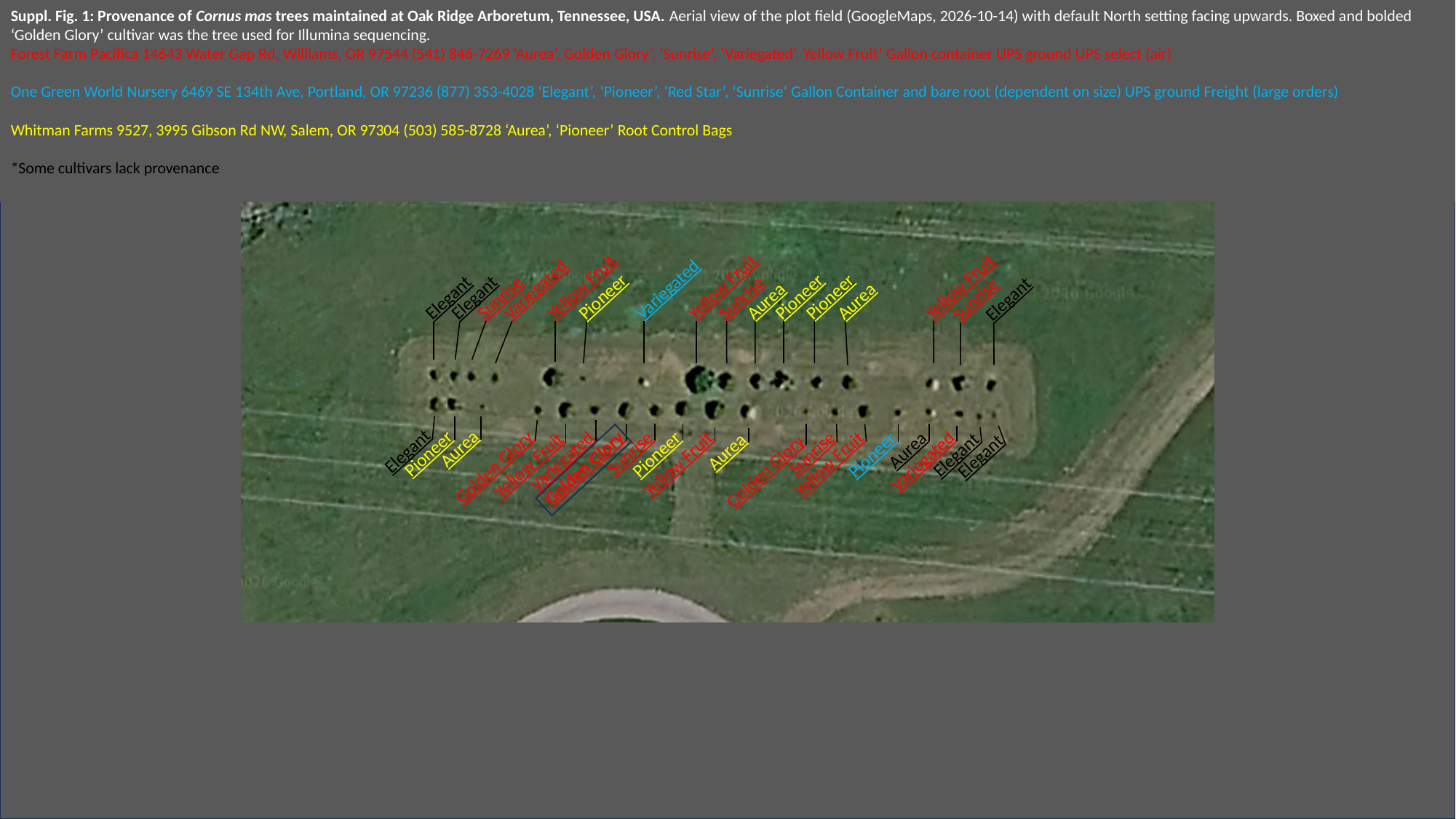

Suppl. Fig. 1: Provenance of Cornus mas trees maintained at Oak Ridge Arboretum, Tennessee, USA. Aerial view of the plot field (GoogleMaps, 2026-10-14) with default North setting facing upwards. Boxed and bolded ‘Golden Glory’ cultivar was the tree used for Illumina sequencing.
Forest Farm Pacifica 14643 Water Gap Rd, Williams, OR 97544 (541) 846-7269 ‘Aurea’, Golden Glory’, ‘Sunrise’, ‘Variegated’, Yellow Fruit’ Gallon container UPS ground UPS select (air)
One Green World Nursery 6469 SE 134th Ave, Portland, OR 97236 (877) 353-4028 ‘Elegant’, ‘Pioneer’, ‘Red Star’, ‘Sunrise’ Gallon Container and bare root (dependent on size) UPS ground Freight (large orders)
Whitman Farms 9527, 3995 Gibson Rd NW, Salem, OR 97304 (503) 585-8728 ‘Aurea’, ‘Pioneer’ Root Control Bags
*Some cultivars lack provenance
Yellow Fruit
Variegated
Aurea
Pioneer
Yellow Fruit
Sunrise
Aurea
Pioneer
Yellow Fruit
Pioneer
Elegant
Sunrise
Variegated
Elegant
Sunrise
Elegant
Aurea
Aurea
Aurea
Elegant
Sunrise
Sunrise
Pioneer
Elegant
Pioneer
Pioneer
Elegant
Variegated
Variegated
Yellow Fruit
Yellow Fruit
Yellow Fruit
Golden Glory
Golden Glory
Golden Glory
